# Myc activity is essential in G2 to maintain mitotic commitment

**DOI:** 10.64898/2026.12.10.772931

**Authors:** Michael A Loycano, Kenneth J Pienta, Sarah R Amend

## Abstract

Cancer remains a leading cause of death globally, with therapy resistance as the major barrier to cure. Endocycling, an alternative cell cycle in which cells bypass mitosis and undergo endoreplication, has been recognized as an adaptive cell state that enables survival following chemotherapy treatment. Endocycling phenotypes in development and stress response are characterized by high-Myc phenotypes. In this study, we found that that endocycling cancer cells following cisplatin or docetaxel treatment instead have a low-Myc phenotype when compared to proliferative cancer cells. Modulating Myc activity at different stages of the cell cycle was sufficient to dictate cell cycle fate in cancer cells. We found that loss of Myc activity in G2 induces mitotic bypass in both proliferative and endocycling cancer cells. Inducing a high-Myc phenotype in endocycling cancer cells using inducible MYC-ER models forces endocycling cancer cells into mitosis, where they undergo mitotic catastrophe. This study uncovers a new role for sustained Myc activity beyond the G1/S transition and establishes Myc as an essential protein for mitotic commitment.

## Introduction

In 2024, there were an estimated 20.6 million new cancer diagnoses and 9.8 million deaths worldwide.^1^ Despite advances in diagnostics and targeted therapy, treatment resistance is the largest barrier towards curative treatment. Therapy resistance is broadly categorized as either intrinsic (survival due to genetic predisposition) or acquired (survival driven by phenotypic adaptation).^2^ While intrinsic mechanisms of resistance have been well-described in response to various therapies, adaptive cell states are emerging as mediators of resistance. Phenotypic plasticity is a newly recognized hallmark of cancer, in which cells traverse biological states through oncogenesis and disease progression.^3,4^ Dormant or non-proliferative cell states are known drivers of chemotherapy resistance and disease recurrence, ultimately causing lethality.^5^

Our group and others have described a rare chemotherapy resistant phenotype that maintains an active cell cycle while remaining proliferatively dormant. These cells survive treatment by undergoing multiple rounds of mitotic bypass, generating large polyploid cells that correlate with poor prognosis and worse patient outcomes.^6–25^ This alternative cell cycle is an evolutionarily conserved process termed an endocycle.^6,26^ Endocycling is known to occur across species in normal development and differentiation processes, as well as stress response programs. The endocycle has two essential components: mitotic bypass by premature APC/C activation following the repression or inhibition of CDK1, and S-phase entry via mitogenic signaling propagated by CDK2.^27^ Several studies have shown high activity signatures of the c-Myc transcription factor drive successive rounds of DNA replication in programmed endocycling during terminal differentiation and stress response of normal tissues.^26,28–34^ c-Myc dynamics have not been described in endocycling cancer cells.

The c-Myc transcription factor, herein referred to as Myc, is a central regulator of cell cycle and metabolic processes, providing the transcriptional framework for proliferation.^35–40^ Myc dysregulation is found in >70% of diagnosed tumors, making it one of the most sought-after therapeutic targets for decades.^41–43^ With the debut of OMO-103, a clinical stage direct dominant-negative Myc-targeting miniprotein, it is essential to understand the efficacy of Myc-targeted therapy on chemotherapy resistant populations and its impact on cell cycle.^44^ In contrast to the high-Myc proliferative cancer phenotype, the polyploidy field has documented high-Myc as a driver of endocycling. Here, we characterize Myc dynamics in endocycling compared to proliferative cancer cells to offer new insights on Myc-targeted therapy on chemotherapy-resistant cancers.

In this study, we show that cancer cells surviving chemotherapy treatment adopt a low-Myc endocycling phenotype. In proliferative cancer models, Myc expression increases through the cell cycle, peaking in G2 prior to mitotic cell division. ECCs show an increase in Myc expression from G1 to G2; however, they have comparatively lower Myc expression and less positivity. We found that Myc depletion is sufficient to induce mitotic bypass in proliferative cancer cells, priming cells for successive endocycles. While Myc depletion in endocycling cells enriches polyploid G1 cells, inhibition does not reduce survival following chemotherapy treatment release. Re-activating a high-Myc phenotype in endocycling cancer cells induces mitotic entry, resulting in mitotic catastrophe. These data suggest a role for Myc activity in the G2/M transition for cells to maintain mitotic commitment. This work begins to reconcile the contradictory cell cycle fates observed in high-Myc phenotypes across fields and provides a new interpretation for low-Myc phenotypes observed in cancer.

## Results

### Endocycling cancer cells have a low-Myc phenotype

PC3 AR null prostate cancer and MDA-MB-231triple-negative breast cancer cell lines were treated with an LD_50_ dose of cisplatin or docetaxel for 72 hours. Treatment was removed and cultures were maintained for up to 10 days (**Figure 1A**). We have previously shown that cells 1-day post treatment release (PTR) are a heterogeneous population comprised of cells actively undergoing DNA repair, many of which will die. By 10-days PTR, the surviving population is predominantly endocycling cells.^18^

**Figure 1.**
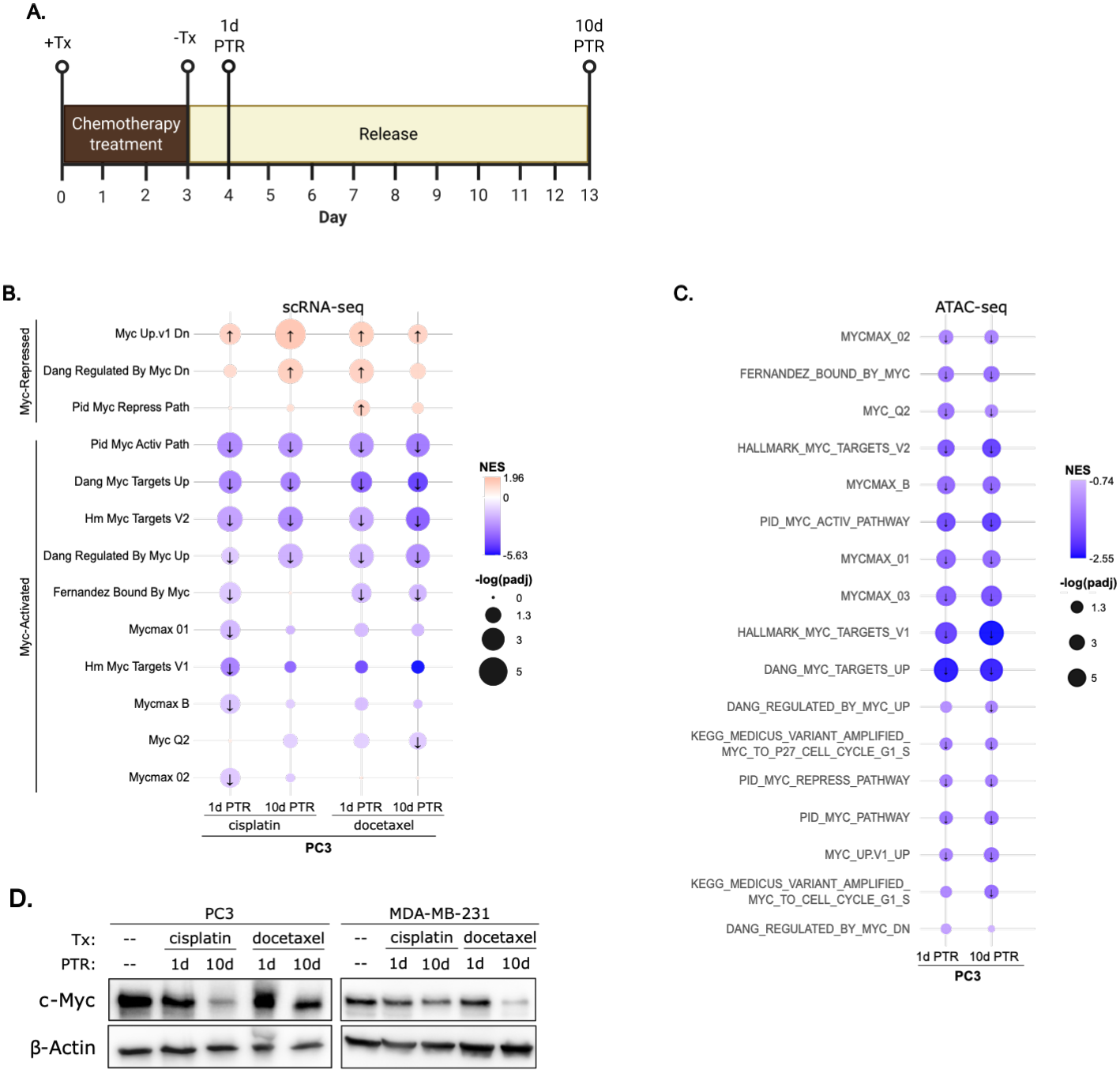
Endocycling cancer cells have a low-Myc phenotype. (A) Schematic showing the chemotherapy induction of endocycling cancer cells and relevant collection times post treatment release. (B) scRNA-seq GSEA of Myc-targeted gene sets in PC3 cells 1- and 10-days post cisplatin or docetaxel treatment removal. GSEA was run to compare Myc activity signatures in cells PTR against untreated proliferative cells. The bubble color corresponds to the net enrichment score (NES) and the size indicates the -log_10_(padj). Arrows show the direction of enrichment relative to their respective untreated parental cells. Bubbles without an arrow have an adjusted p-value > 0.05. (C) ATAC-seq GSEA of Myc-targeted gene sets in PC3 cells 1- and 10-days post cisplatin treatment removal. GSEA was run to compare promoter accessibility of Myc target genes in cells PTR against untreated proliferative cells. Bubble color, size, and arrows are interpreted the same as panel A. (D) Western blots showing decreased Myc protein in PC3 and MDA-MB-231 cells 10-days PTR compared to untreated proliferative PC3 and MDA-MB-231 cells.

To investigate the Myc activity in endocycling cancer cells that survive chemotherapy treatment, we analyzed existing scRNA-seq datasets from PC3 and MDA-MB-231 cells that survived 1 and 10 days following chemotherapy treatment release (see *Methods* for dataset sources). Gene set enrichment analysis (GSEA) of scRNA-seq datasets was used to determine the relative amount of Myc activity in chemotherapy-induced endocycling cells compared to their untreated proliferative parental cells (**Figure 1B, S1A).** A collection of validated gene sets with minimal overlap **(Figure S1C)** was chosen to represent genes whose expression is typically repressed or activated by Myc activity. Gene sets were selected to represent all biological pathways associated with Myc activity. Gene sets that were not significant or did not compute a p-value were excluded from subsequent analysis. In all models tested, Myc-repressed genes showed increased expression following treatment removal, while Myc-activated targets had decreased expression. Overall, this indicated a global repression of Myc activity in endocycling cancer cells that is not influenced by pathway or function.

We next evaluated ATAC-seq datasets from these same models. We found that the promoter region of Myc-activated genes showed decreased accessibility in cells 1- and 10-days post cisplatin removal (**Figure 1C, S1B)**. Myc-repressed gene sets did not show any significant changes in promoter accessibility. This trend was not restricted to specific pathways and represents a global reduction in validated Myc target genes. In addition to curated gene sets, chromatin regions identified as differentially accessible by ATAC-seq were analyzed for the presence of the Myc DNA binding motif. Differential accessibility was defined using a log2FoldChange threshold of 0.5 and an adjusted p-value < 0.05. We found a consistent association between motif presence and decreased chromatin accessibility across all genomic regions **(Figure S1G)** and specifically within promoter regions **(Figure S1H)**. Together, these data demonstrate a coordinated repression of Myc activity at the transcription and chromatin accessibility levels. While Myc is described as a non-pioneer transcription factor^45^, recent work has shown Myc engagement at inaccessible sites.^46^ This engagement enhances the binding of pioneer factors to trigger epigenetic remodeling.^47^ In light of these findings, we hypothesize that Myc binding motifs are inaccessible due to repression of Myc activity.

To test this hypothesis, we evaluated mRNA expression of the MYC gene in the scRNA-seq dataset. Transcription of the MYC gene shows more cell-to-cell heterogeneity after treatment release but lacks the necessary consistent and significant decrease to explain the repression of target genes **(Figure S1D, S1E)**. This is supported by ATAC-seq analysis showing that chromatin accessibility of MYC **(Figure S1I)** and enhancer regions regulating MYC expression **(Figure S1J)** remains largely unchanged after treatment removal.

Next, we looked at Myc protein to see if the low Myc activity signature was reflected at the protein level. We found that cells 10-days PTR had decreased Myc protein (**Figure 1D**). Since the decreased protein level cannot be attributed to transcriptional repression, we hypothesized that Myc was being post-translationally regulated. Accumulation of Myc protein was observed after a 5-hour pulse of MG132, an inhibitor of the 26S proteasome, indicating proteasomal degradation **(Figure S1F)**.

### Proliferative G2 cells have higher Myc expression than endocycling G2 cells

Based on previous reports of high-Myc endocycling phenotypes, we hypothesized that the low Myc activity signature was linked to cell cycle phase. To map Myc expression across the cell cycle, PC3 and MDA-MB-231 cells that survived 10 days after 72-hour cisplatin or docetaxel treatment were co-stained for Myc and Geminin with DAPI to distinguish cell cycle phase (**Figure 2A**). Consistent with previous reports^18^, cells 10-days PTR had larger cell and nuclear size and showed progressively increased DNA content (Figure 2D). Consistent with the decreased Myc expression data in Figures 1 and S1, we found a decrease in overall Myc positive cells and an overall decrease in Myc staining in expressing cells at the single-cell level compared to parental controls (**Figure 2B, S2A**, **S2B, S2E)**.

**Figure 2.**
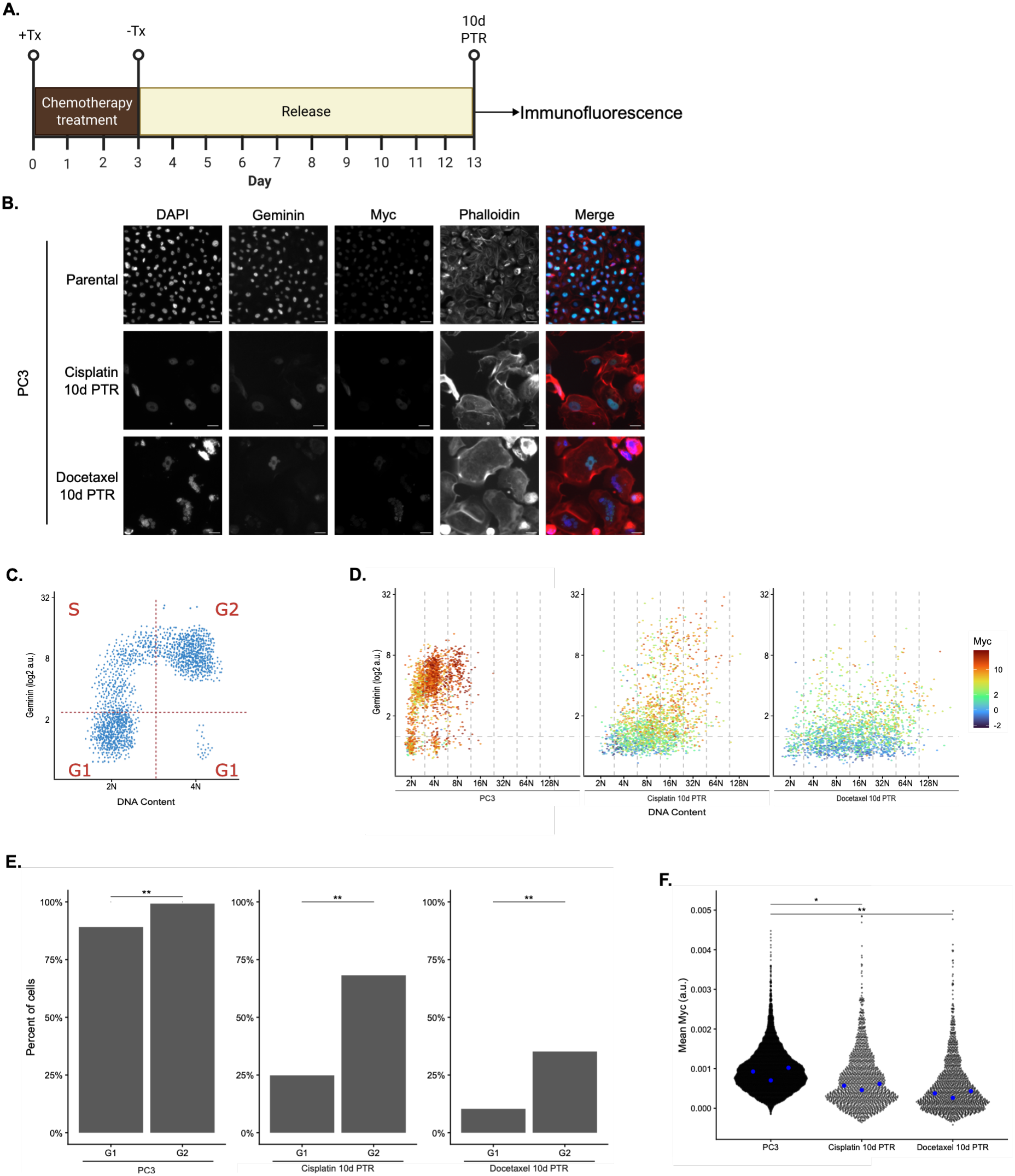
Myc expression peaks in G2. (A) Schema demonstrating the experimental design for the data represented in the subsequent panels. Briefly, cells were treated with LD50 cisplatin or docetaxel for 72 hours. The drug was washed out, and cells were cultured in fresh media until 10-days PTR. Cells were fixed and stained with DAPI, Phalloidin, and antibodies against Geminin and and c-Myc for immunofluorescent imaging. (B) Immunofluorescence images of untreated PC3 cells and cells 10-days PTR of cisplatin or docetaxel. DAPI (blue), Geminin (cyan), Myc (green), and phalloidin (red). All cells imaged at 10X. Scale bar = 50µm. (C) Simulated data to guide interpretation of panel D. DNA content (x-axis, log_10_ transformed) was quantified from DAPI staining. Ploidy was called based on parental cell populations. Vertical dashed lines represent ploidy bins. Mean nuclear geminin staining (y-axis, log_2_ transformed) was quantified and gated to differentiate G1 cells from S/G2 cells. The horizontal dashed line represents the geminin +/- threshold. (D) Quantification of PC3 parental cells, 10-days PTR from cisplatin, and 10-days PTR from docetaxel. Each dot represents one cell. The color of the dot corresponds to the z-score normalized Myc expression detected. Data from three biological replicates were merged after internal normalization and 2000 random cells per condition were plotted. (E) Percent of cells positive for Myc staining in G1 and G2 phases of the cell cycle by experimental condition. Myc-positive was defined as mean nuclear intensity greater than the 99^th^ percentile of the respective no-primary control. Statistics were calculated in R using Dunnett’s test to compare the percent of Myc-positive cells in G1 vs G2 for each sample. (PC3 p.adj = 0.00156; Cisplatin 10d PTR p.adj = 0.00751; Docetaxel 10d PTR p.adj = 0.00502). (F) Quasirandom scatter plot showing the mean nuclear Myc intensity in G2 cells for each condition. All cells from each replicate are shown. Blue dots represent the median of each biological replicate used for statistical comparisons. Statistics were calculated in R using Dunnett’s test to compare the median expression in each each group against the PC3 control. (Cisplatin 10d PTR vs PC3: p.adj = 0.0220; Docetaxel 10d PTR vs PC3: p.adj = 0.00265).

DAPI staining was quantified to determine DNA content of cells. The parental population was used as a reference for 2N and 4N peaks to annotate higher ploidies observed in cells 10-days PTR **(Figure S2C, S2D)**. Geminin expression was quantified to distinguish cells in S/G2 (geminin +) from G1 (geminin -) and plotted against DNA content (**Figure 2C**). Myc expression was quantified and z-score normalized to the mean fluorescence intensity (MFI) of the respective no-primary controls. G2 cells showed the highest Myc expression for each sample, regardless of DNA content (**Figure 2D, S2F)**. Within each experimental condition, we evaluated the percent of Myc-positive cells in G1 and G2 populations. In PC3 cells, while 10d PTR cisplatin and docetaxel groups had overall lower positivity compared to untreated controls, both parental and endocycling cells showed higher Myc positivity in G2 versus G1 (Figure 2E, 2F). In MDA-MB-231, non-treated proliferative cells maintain similar expression levels in G1 and G2, while 10d PTR cisplatin and docetaxel groups had higher Myc positivity in G2 versus G1 (Figure S2F, S2G, S2H).

The high-Myc phenotype observed in G2 proliferative cells, paired with the increase in Myc positivity in G2 endocycling cells suggested that the temporal activity of Myc through the cell cycle may be important for cell cycle fate. While it is well established in the literature that Myc activity is essential for the G1-to-S transition, the necessity of Myc in G2 and transition to mitosis has not been established. We hypothesized that the lower Myc phenotype and increased Myc negativity in endocycling cells in G2 contributes to mitotic bypass.

### Myc inhibition induces mitotic bypass

We next tested if Myc inhibition was sufficient to induce mitotic bypass in proliferative cells. To monitor cell cycle progression, we utilized PC3 cells that were engineered to express a Ki67-T2A-FUCCI reporter^48^, consisting of a Cdt1 degron fused to mCherry to mark G1 and a Geminin degron fused to mAzami Green to mark S, G2, and M phases^18^. MYCi975^49^, a small molecule which disrupts MYC/MAX dimerization, was used to inhibit Myc activity. Cells were treated with IC_50_ MYCi975 or DMSO vehicle control for 72 hours and imaged in 4-hour intervals to evaluate cell proliferation and cell cycle phase (**Figure 3A**). The percent change in cells per field of view was calculated during the treatment period, with DMSO control populations showing a ∼24 hour doubling period as expected (**Figure 3B**). MYCi975 treatment had a cytostatic effect, with no cell proliferation observed. Cell cycle phase was assessed by Ki67-T2A-FUCCI oscillations in the treated population. At the beginning of treatment, the majority of cells were in S or G2 phase (Geminin-mAG+). Within 48 hours of MYCi975 treatment, the non-proliferative population showed G1 enrichment (Cdt1-mCherry+) (**Figure 3C**). The G1 enrichment following MYCi975 treatment without a meaningful increase in cell number is consistent with mitotic bypass. We mapped the fates of cells in S or G2 at the time of MYCi975 treatment to quantify the frequency of mitotic entry and mitotic bypass. During the treatment period, 93% of DMSO vehicle-treated cells in S or G2 entered mitosis, compared to only 34% of MYCi975 treated cells (p = 0.0006; paired t-test) (**Figure 3D**). Mitotic bypass was only observed in 4% of DMSO vehicle-treated cells, compared to 65% of MYCi975 treated cells (p = 0.0009; paired t-test) (**Figure 3E**). Cells that bypassed mitosis in response to MYCi975 were tracked after treatment release to monitor their cell cycle fate. Cells were followed until they entered mitosis, died, or the imaging window ended (7-days post treatment release) **(Figure S3D)**. 67% of the cells underwent cell death, 13% entered mitosis, and 20% of the tracked cells survived without entering mitosis. Typical cell cycle distribution was restored within 2-3 days, and cells underwent a full cell doubling within 6 days **(Figure S3A, S3B, S3C)**. This data indicates that Myc inhibition is sufficient to induce an initial mitotic bypass but that the endocycle is not sustained following release of Myc inhibition.

**Figure 3.**
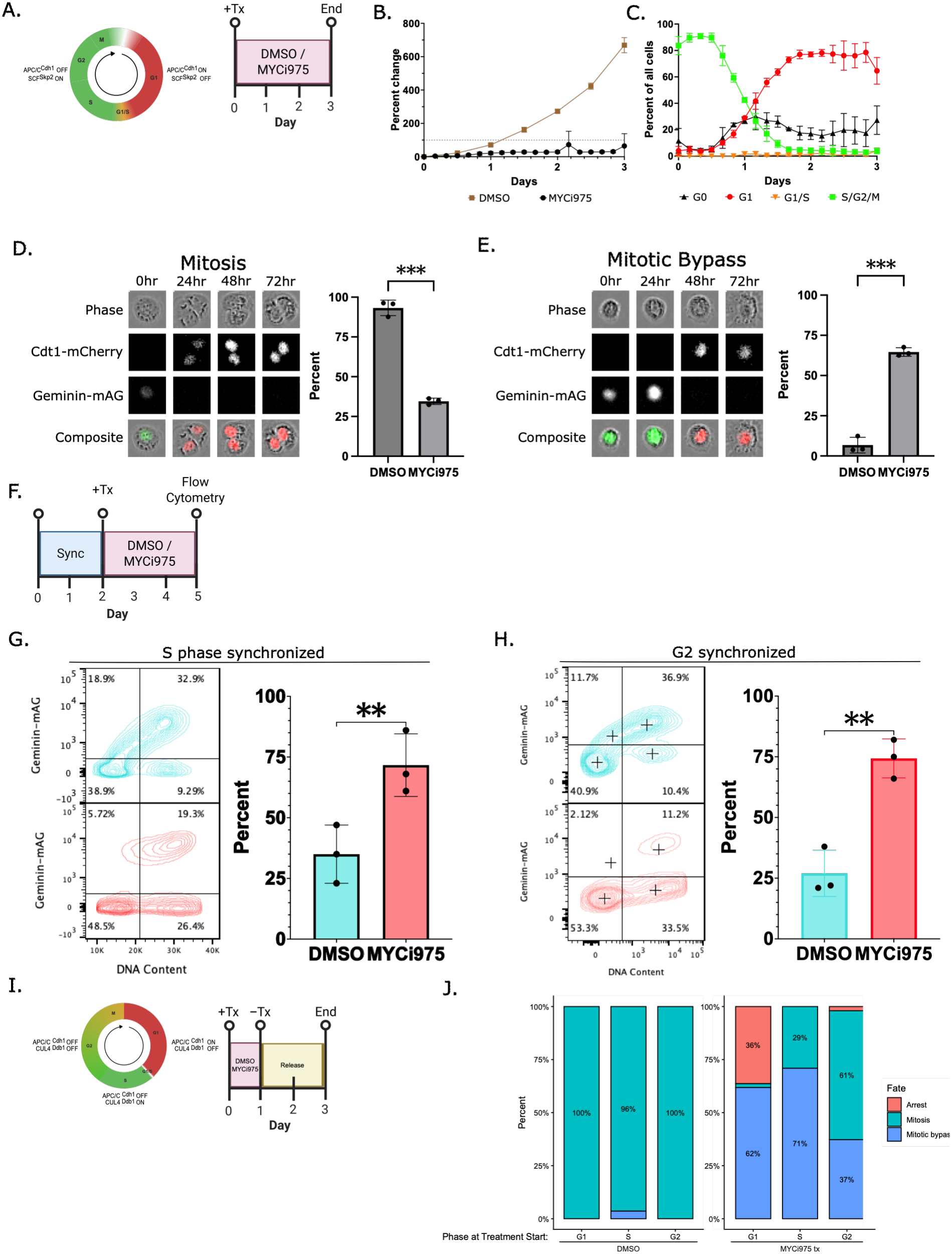
Myc inhibition induces mitotic bypass. (A) Experimental schema. Ki-67-T2A-FUCCI-expressing PC3 cells were treated with MYCi975 or DMSO for 72hours and imaged in 4-hour intervals. (B) Percent change of cells calculated from cell counts. n=3 (C) Quantification of cell cycle distribution during MYCi975 treatment as indicated by reporter. (D) Representative images of cell fate annotated as mitosis. Cells were manually tracked using a custom FIJI plugin from the start of treatment until mitotic entry, mitotic bypass, or the end of treatment. The percent of S/G2 cells that enter mitosis during the treatment period is shown in the bar graph. (paired t-test; p=0.0006) (E) Representative images of cell fate annotated as mitotic bypass. The percent of S/G2 cells that bypassed mitosis during the treatment period is shown in the bar graph. (paired t-test; p=0.0009). (F) Experimental schema. Ki-67-T2-A-FUCCI-expressing PC3 cells were synchronized in S phase or G2 using a double thymidine block. Synchronized cells were treated with MYCi975 or DMSO for 72 hours and harvested for flow cytometry to analyze DNA content and reporter expression. (G) Flow cytometry contour plot of DNA content vs Geminin-mAG of S phase synchronized cells treated with MYCi975 (red) or DMSO (blue). Bar plot shows the percent of 4N cells that underwent mitotic bypass, defined as 4N Geminin-mAG-negative (paired t-test; p = 0.0026). (H) Flow cytometry results of G2 synchronized cells treated with MYCi975 or DMSO. Bar plot shows the percent of 4N cells that underwent mitotic bypass, defined as 4N Geminin-mAG-negative (paired t-test; p = 0.0036). (I) Experimental schema. PC3 cells were engineered to express the FUCCI(CA)5 reporter to distinguish cells in S phase from cells in G2. Asynchronous cells were treated with MYCi975 or DMSO for 24 hours. The drug was washed out and cells were monitored during a 48-hour recovery. Images were acquired in 20-minute intervals for single-cell tracking and in-silico synchronization. (J) Quantification showing the occurrence of annotated cell fates, stratified by the cell cycle phase as treatment initiation. The mean of 3 biological replicates is shown.

We observed that MYCi975-treated cells in S or G2 based on Geminin-mAG FUCCI reporter activity both underwent mitotic bypass (65%) and mitotic entry (34%). We hypothesize that cell cycle progression through S, early G2, and late G2 influences this Myc-regulated mitotic decision point.

To test this hypothesis, Ki-67-T2A-FUCCI PC3 cells were synchronized in S phase or G2 phase using a double thymidine block. S phase enrichment was observed at the end of the thymidine treatment, and G2 enrichment was observed 7 hours after release **(Figure S3E)**. Following synchronization, cells were treated for 72 hours with MYCi975 or DMSO and harvested for cell cycle analysis via flow cytometry (**Figure 3F**). Mitotic bypass was defined as cells containing 4N DNA content and absence of the Geminin mAzami green reporter. Cells synchronized in either S (**Figure 3G**) or G2 (**Figure 3H**) showed a significant increase in mitotic bypass cells. Nearly all treated cells in both synchronized phases were positive for the G1 Cdt1-mCherry reporter **(Figure S3F)**.

Cells that underwent mitotic bypass would be 4N ploidy but negative for the G2 Geminin-mAG reporter, versus typical 4N cells that would remain G2 reporter positive. In the gated 4N populations from cells treated in S phase, we found that in 72% of the 4N cells underwent mitotic bypass (i.e., 4N G1) versus 35% of DMSO vehicle-treated cells (p=0.0026; paired t-test). Similarly, Myc inhibition of cells in G2 resulted in mitotic bypass in 74% of cells cells versus 27% of DMSO control treated cells (p=0.0036; paired t-test). DNA content at time of harvest was unchanged between S phase and G2 synchronized cells, resembling that of an asynchronous population **(Figure S3G)**. This indicates that some cells successfully progressed through mitosis, despite the significant enrichment of 4N G1 cells.

To validate these observations, PC3 cells were engineered to express the FUCCI(CA)5 reporter, which distinguishes S phase from G2 phase by using a mutant Cdt1 degron.^50^ Asynchronous cells were treated with MYCi975 or DMSO for 24 hours and monitored for 48 hours after drug washout (**Figure 3I**). Cells were imaged in 20-minute intervals for single-cell tracking with manual fate annotation of mitosis, death in mitosis, mitotic bypass, or cell death. Individual cells were tracked until they reached an observable fate or the imaging window ended. Cells that did not reach one of the specified fates during the imaging window but maintained their cell cycle state were annotated as arrested. Cell fate was stratified by cell cycle phase at the time of treatment. All annotated fates are shown in **Figure S3H**. We focused on cells that exhibited cell cycle arrest, success mitotic division, or mitotic bypass (**Figure 3J**). Nearly all cells in the DMSO condition entered mitosis as expected, regardless of starting cell cycle phase. Cells treated with MYCi975 showed a significant increase in mitotic bypass.

Of the cells that were in G1 at time of MYCi975 treatment, 36% remained arrested in G1, while the remaining 64% of cells progressed into S phase. Only 2% of cells continued into mitosis; the remaining 62% bypassed mitosis. Cells in S phase at the time of treatment showed the greatest occurrence of mitotic bypass (71%). The remaining 29% of the cells starting in S phase progressed into mitosis. The population of cells in G2 at the time of treatment showed the highest rate of mitosis (61%), while only 37% of cells bypassed mitosis. This data supports our hypothesis, showing that the highest occurrence of mitotic bypass comes from cells in S phase, whereas most of the cell divisions are from cells originating in G2 at the time of treatment.

### Myc induction induces mitotic entry in endocycling cancer cells

Based on our observations that Myc inhibition induces mitotic bypass, we tested if induction of Myc activity in already endocycling cells was sufficient to force mitotic entry. PC3 cells were engineered to constitutively express the MYC-ER (functional Myc) or MYC^Δ106–143^–ER (inactive Myc negative control) constructs. These chimeric proteins are sequestered in the cytoplasm until 4-hydroxytamoxifen (4-OHT) is added to the culture media, induced nuclear translocation and permitting Myc activity (**Figure 4A**). As above, PC3 cells were treated with cisplatin or docetaxel for 72 hours and treatment was washed out. Cultures were then kept under 4-OHT to induce Myc activity from 1 day PTR to 10 days PTR (**Figure 4B**). In the MYC^Δ106–143^-ER expressing controls, there was no change in viability upon 4-OHT exposure. Prolonged Myc induction in PC3-MYC-ER cells exposed to 4-OHT reduced survival by 50% (**Figure 4C**). There were no mitotic colonies present in any of the conditions tested, indicating that Myc induction did not induce cell division in these cisplatin- or docetaxel-induced endocycling cancer cells.

**Figure 4.**
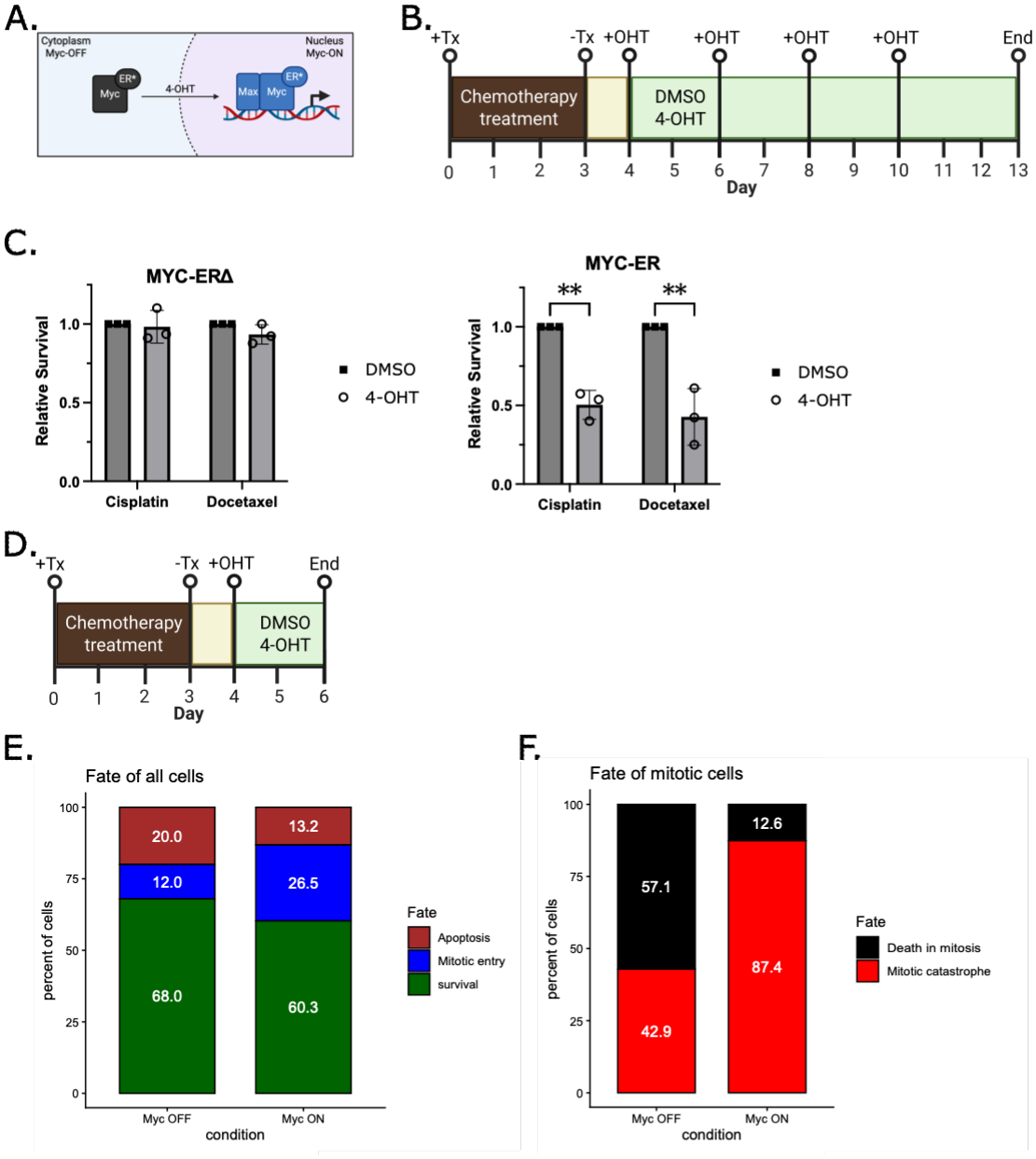
Myc induction induces mitotic catastrophe in endocycling cancer cells. (A) Schema introducing Myc-ER inducible models. (B) Experimental schema. Cells were treated with chemotherapy for 72 hours and the drug was washed out. Media containing DMSO or 250nM 4-hydroxytamoxifen (4-OHT) was added 1-day PTR every 48 hours until cells reached 10-days PTR. Cells were counted for viability. (C) Viability of cells 10-days PTR after induction of transcriptionally inactive Myc (left) or functional Myc (right). (D) Experimental schema. Myc-ER-FUCCI(CA)5-expressing cells were treated with cisplatin for 72-hours. Media containing DMSO (Myc-OFF) or 4-OHT (Myc-ON) was added to cells 1-day PTR. Cells were imaged in 20-minute intervals for single-cell tracking to map cell fate. (E) Fate of all tracked cells, annotated as apoptosis, mitotic entry, or survival. The mean of all biological replicates is shown. (F) Fate of cells that entered mitosis as annotated in panel E. Cells that reached an observable fate during the imaging window are plotted. Observed fates were death in mitosis or mitotic catastrophe.

We hypothesized that the reduced cell survival in endocycling cancer cells following Myc induction was related to regulation of the mitotic decision point. To test this hypothesis, PC3-MYC-ER cells were engineered to express the FUCCI(CA)5 reporter and treated with cisplatin for 72-hours and chemotherapy was washed out. 1-day PTR, DMSO (Myc OFF) or 4-OHT (Myc ON) was added to the media to induce Myc activity (**Figure 4D**). Cells were imaged every 20-minutes during a 48-hour imaging window and tracked to map cell fate. Primary fates were annotated as apoptosis, mitotic entry, or survival. Cells that entered mitosis were assigned secondary fates of either death in mitosis (observable cell death during mitotic rounding) or mitotic catastrophe (cells that re-adhered to the plate with a non-viable micronucleated morphology). Cells were excluded from analysis if they did not have an observable fate after mitotic entry. No successful mitoses were observed.

Cells in the Myc ON condition showed decreased rates of apoptosis (13.2% vs 20%) and normal survival (60.3% vs 68%) compared to Myc OFF cells (**Figure 4E**). Importantly, while no *successful* mitoses were observed, Myc ON cells showed increased rates of mitotic entry (26.5% vs 12%), indicating that high-Myc does promote the G2-to-M transition in endocycling cancer cells (**Figure 4E**). Tracking cells through mitosis showed that Myc OFF cells had higher rates of death during mitosis (57.1% vs 12.6%), whereas Myc ON cells primarily exhibited mitotic catastrophe (87.4% vs 42.9%) (**Figure 4F**).

### Discussion

While Myc has typically been described as an essential G1/S transcription factor, recent reports have highlighted the importance of sustained mitogenic signaling to maintain G2 phase^51^. Similarly, Myc expression has been shown to exhibit pulsatile patterns through the cell cycle that vary significantly cell-to-cell.^52^ In this study, we show that therapy-induced endocycling cancer cells have a low-Myc phenotype (**Figure 1, S1)** compared to proliferative cancer cells, including from Myc-regulated transcriptional activity (Figure 1), at the bulk protein level (Figure 1), and at the single-cell protein level (Figure 2). Across the cell cycle, we found that Myc expression is higher in G2 than G1 in both PC3 mitotic cells and PC3 and MDA-MB-231 endocycling cancer cells (**Figure 2D-E, S2F-G)**. Despite the overall lower Myc activity and expression levels in endocycling cancer cells, we observed Myc expression oscillation, climbing in G2 before decreasing again to a Myc-low or -negative G1 state. This suggested that Myc activity in G2 may be essential to maintain the G2 phase and a commitment to mitotic entry. It has been documented previously that Myc degradation during mitosis is necessary for mitotic fidelity.^53^ The absence of mitotic entry in cells 10-days PTR made the contrast between G1 and G2 Myc expression a potential determinate of cell cycle fate for further evaluation.

Depleting Myc activity through the use of MYCi975 was sufficient to induce mitotic bypass in both proliferative cells and endocycling cells (**Figures 3, S3)**. Our data suggests that the previous reports of G1 arrest resulting from Myc inhibition may largely consist of 4N G1 cells. We found that loss of Myc activity after the restriction point is sufficient for most cells to bypass mitosis and enter G1. Myc inhibition in experimentally or *in silico* synchronized cells showed that not every cell in S or G2 bypass mitosis in response to the treatment (**Figures 3D-3J, S3D, S3F-H)**. We hypothesize that the cells that enter mitosis and divide, rather than bypassing into G1, are cells that have sufficient sustained mitogenic signaling to facilitate the G2-to-M transition. This may be explained by the previously reported cell heterogeneity in Myc pulses, suggesting that cells expressing more Myc protein may be more resilient to inhibitor treatment to enter mitosis. Alternatively, the G2 cells that enter mitosis may have already reached a necessary threshold of gene expression needed, rendering Myc inhibition ineffective at modulating cell cycle dynamics.

Monitoring the fates the cells that bypassed mitosis in response to Myc inhibition showed that the majority of cells (67%) died after drug washout **(Figure S3D)**. These cells underwent cell death with or without proceeding through a second S phase, suggesting the role of a p53-independent tetraploidy G1 checkpoint that may contribute to this phenotype. While the upstream mechanism of cell death was not studied here, this mechanism is notably absent in chemotherapy-induced endocycling cancer cells. This data provides a new level of insight to the mechanisms that contribute to Myc inhibition-induced cell death. 13% of the cells that survived this mitotic bypass proceeded through a subsequent cell cycle after drug washout and entered mitosis. Previous studies have shown mitotic bypass as a sufficient step in inducing senescence in response to certain stimuli;^54^ our data suggests that Myc inhibition is not one of those stimuli. This rare population that re-enters mitosis following Myc inhibition-induced mitotic bypass leads us to hypothesize Myc inhibition treatment may induce a reservoir of 4N G1 cells retaining the capacity to produce progeny cells. Following genome re-replication, these progeny cells arising from polyploid mitoses could have increased aneuploidy and aberrant genomic modifications^55,56^, warranting future investigation. The remaining 20% of 4N G1 cells neither entered mitosis nor died following drug washout during our imaging window, proceeding through a subsequent cell cycle. Some of these cells were observed to bypass mitosis a second time. It will be important for future studies to evaluate the long-term effects of these surviving cells and determine if endocycling cancer cells arise as a persistent phenotype in response to Myc inhibitor therapy.

Myc modulation following chemotherapy treatment release showed that the temporal gain or loss of Myc activity influenced cell cycle fate and survival trajectory of endocycling cancer cells. Survival in response to Myc inhibition differed by chemotherapy agent **(Figure S3J)**. Cisplatin-treated cells did not show altered survival at the end of the Myc inhibition treatment period or 7-days after drug washout. In contrast, Myc inhibition of docetaxel-treated cells resulted in an initial decrease but a long-term increase in cell survival. Previous work has shown that silencing Myc activity reduces cell death after taxane-induced mitotic slippage.^57^ Whereas Myc was depleted during taxane exposure in that study, we introduced Myc inhibition after docetaxel removal. Our findings suggest that Myc inhibition can reduce delayed cell death from taxane exposure, despite an initial decease in survival. Myc inhibition did not prevent genome re-replication, as the DNA content was unchanged compared to DMSO-treated controls; however, G1 enrichment was observed, suggesting Myc inhibition promoted successive mitotic bypass **(Figure S3K-L)**. In contrast, re-activating Myc activity post chemotherapy release significantly decreased cell survival and the emergence of endocycling cancer cells (**Figure 4C**). This reduction is attributed to pushing cells into a lethal mitosis (**Figure 4E**) that results in mitotic catastrophe (**Figure 4F**). This data suggests that the presence and abundance of ECCs in patient tumors may be a meaningful prognostic factor for Myc inhibitor therapy. Future studies should evaluate the efficacy of Myc inhibition on chemotherapy-resistant tumors that show an enrichment of ECCs.

## Methods

### Cell Culture

PC3 and MDA-MB-231 cells were maintained in RPMI and DMEM media, respectively, supplemented with 10% FBS and 1% penicillin/streptomycin. Cultures were incubated at 37°C with 5% relative humidity. TrypLE Express (Gibco #12604013) was used to passage cells at 80% confluence. Cells were regularly authenticated by STR profiling and confirmed mycoplasma negative.

### Cell Line generation

pLenti-FUCCI(CA)5 plasmid was obtained from Addgene (gift from Neville Sanjana; Addgene #223176) as a bacterial agar stab. Overnight bacterial cultures were grown in LB Broth with 100ug/mL ampicillin at 37°C while shaking. Plasmids were isolated using Qiagen Plasmid Kit (Qiagen #12125) per manufacturer instructions and sequenced through Plasmidsaurus. The lentivirus transfection complex was prepared by combining 2ug of pLenti-FUCCI(CA)5 with pMD2.G (gift from Didier Trono; Addgene #12259) and psPAX2 (gift from Didier Trono; Addgene #12260) in a 9:1:8 ratio in 400uL of OptiMem media (Gibco #31985062) with 10uL Xtreme GENE transfection reaction reagent (Roche #6366244001). The complex was incubated for 30 minutes at room and added dropwise to a T-150 of HEK293T cells cultured with OptiMem media. 24 hours after transfection, target cell media supplemented with 30% FBS was added to the collect virus particles for 24 hours. Viral media was passed through a 0.45um filter and polybrene (Millipore #TR-1003) was added 1:1000. 1.2e5 target cells were seeded in 200uL of viral media per well of a 96-well plate. Target cells were serially diluted 1:1 down a column of the plate. Media was replaced with complete media after a 24-hour transduction. Two days later, cells were cultured in selection media containing 200ug/mL zeocin (ThermoFisher #R25001). After selection was complete, cells from wells with highest fluorescence were pooled and expanded. Single cell clones were grown from cells exhibiting strong fluorescence signal.

pBABE-puro-cMycERTM and pBABE-puro-cMycERTMD106-143 plasmids were obtained from Dr. Chi Van Dang (Johns Hopkins University, School of Medicine) and previously described^57^. Cell line engineering following the protocol detailed above. Briefly, virus particles were produced using HEK293T cells transfected with the following retrovirus complex: pBABE-puro-cMycERTM or pBABE-puro-cMycERTMD106-143 mixed with pMD2.G (gift from Didier Trono; Addgene #12260) and pUMVC (gift from Bob Weinberg; Addgene #8449) in a 9:1:8 ratio in serum-free media. Target cells were transduced in 10cm dishes with 8ug/mL polybrene. After a 48-hour recovery, 2ug/mL puromycin-treated media was used for selection. Single cell clones were produced by limited dilution across 96-well plates. Ki67-T2A-FUCCI cells were previously described.^18,25^

### Drug Treatments

Endocycling was induced by treated cells with an LD_50_ dose of cisplatin or docetaxel for 72 hours as determined by alamarBlue assays (Invitrogen #DAL1025). PC3 cells were treated with 6µM cisplatin or 5nM docetaxel. MDA-MB-231 cells were treated with 12µM cisplatin or 5nM docetaxel.

To demonstrate proteasomal degradation of Myc following treatment removal, PC3 cells were treated with 10µM MG-132 (Millipore Sigma #474791) prepared in DMSO.

The IC_50_ dose of MYCi975 (SelleckChem #S8906) (8µM) was determined by alamarBlue assay and confirmed with western blot.

### ATAC-seq and Gene set enrichment analysis

scRNA-seq and ATAC-seq data processing was previously described.^58^ Gene sets were obtained from MSigDB. scRNA GSEA was performed comparing each treatment timepoint to its respective parental control. ATAC-seq differential accessibility analysis was conducted using DESeq2 (v1.46.0).^59^ Genomic regions were annotated using ChIPSeeker (v1.42.1) and the hg38 reference genome assembly via TxDb.Hsapiens.UCSC.hg38.knownGene (v3.20.0).^60,61^ GSEA was performed on differentially accessible promoter regions results using the fgsea (v1.32.4) R package.^62^ For ATAC-seq regions with multiple peaks annotated to the same region, the peak with the most significant Wald statistic from DESeq2 was used. Bubble plots were made using ggplot2 (v4.0.2).^63^ Figures S1D and S1E were made using Gviz (v1.50.0) after extracting consensus peaks from the MYC locus and surrounding 3mb region.^64^

### Motif analysis

The Myc DNA binding motif frequency matrix (MA0059.1) was obtained from JASPAR2022 (v0.99.8).^65^ Motifs were identified in differentially accessible regions using motifMatchr (v1.28.0).^66^ Differentially accessible regions were identified using a log2FoldChange threshold of 0.5 and adjusted p-value of 0.05. A contingency table was constructed for each sample to compare motif presence / absence vs decreased / increased accessibility. Odds ratio, 95% confidence interval, and p-values were calculated using Fisher’s exact test.

### Western Blot

Cells were harvested, snap frozen in liquid nitrogen, and lysed using cold RIPA (Sigma #R0278) with Halt Protease and Phosphatase Inhibitor Cocktail (Thermo Scientific #1861281) while rotating at 4° for 1 hour. Lysates were clarified by centrifugation (15,000g, 15min, 4°C). Pierce BCA assay was used to quantify protein concentration on a FLUOstar Omega plate reader. 4x Laemmli loading buffer with BME was used to prepare each sample prior to boiling (95°C, 10min). Protein was resolved using 4-20% precast polyalcrylamide gels (BioRad #4561094) in Tris/Glycine/SDS buffer (BioRad #1610732) and transferred to nitrocellulose membranes (BioRad #1704158) using the BioRad TransBlot Turbo. Membranes were blocked in casein (Sigma #B6429) or Chemi Blot Blocking Buffer (Azure Biosystems #AC2148). Primary antibodies (see table) were diluted in blocking buffer and incubated overnight at 4°C. Membranes were washed 3x with TBST (5min shaking). Secondary antibodies were diluted with blocking buffer and incubated for 60 min (RT). Membranes were washed 3x with TBST (5 min shaking) and subsequently imaged. Fluorescent blots were imaged on the LICOR Odyssey (Figure 1E, S1G). Chemiluminescent blots were visualized using Radiance ECL (Azure Biosystems #AC2204) and imaged using the Azure Biosystems ChemiSolo (Figure 1D, S1F).

### Immunofluorescence staining

Cells were washed 3x for 5 min with PBS to remove excess media. 4% paraformaldehyde diluted in PBS was used for fixation, followed by additional PBS washes (3x, 5 min). Cells were blocked and permeabilized using Cell Signaling Technology’s Immunofluorescence Blocking Buffer (CST #12411) for 1 hour at room temperature. Primary antibodies were incubated overnight at 4°C. Cells were washed 3x with PBS for 5 min to remove unbound primary antibody, followed by secondary antibody incubation for 1 hour at room temp with 2.5µM DAPI dilactate (ThermoFisher #D3571) and 1x Phalloidin DyLight 594 (CST #12877S). Excess unbound antibody was washed off with PBS. Invitrogen SlowFade Glass Antifade Mountant (ThermoFisher #S36917) was used to protect against photobleaching during imaging. Primary and secondary antibodies were diluted in Cell Signaling Technology’s Immunofluorescence Antibody Dilution Buffer (CST #12378). Antibodies and dilutions used are provided in the table below.

Images were taken using a Zeiss Observer Z1 microscope (ZEN Pro 2.0) using an EC Plan-Neofluar 10x/0.30 Ph 1 objective and AxioCamMRm3 camera. Images were processed using CellProfiler v4.2.6 to segment nuclei and measure fluorescent channels. R was used for data processing and analysis. Myc positive/negative gates were determined for each sample using the 99^th^ percentile of respective no-primary controls. Geminin positive/negative gates were determined visually. DNA content of high ploidy endocycling cells was determined using the 2N MFI of the parental control population. Statistical analysis was done in R using one-way ANOVA followed by Dunnett multiple comparisons test (rstatix v1.1.0)^67^ for comparisons described in figure legends. P-values < 0.05 were considered significant. Plots were made using ggplot2 (v4.0.3)^63^ and ggpubr (v1.0.0)^68^.

### Live cell imaging

Cells were seeded in an appropriate multi-well plate and maintained in a Sartorius SX5 Incucyte during the length of the experiment. Cells were imaged in 4-hour intervals for bulk-population analyses or 20-minute intervals for single-cell tracking. Downstream analyses were done in FIJI.

### Single-cell tracking

Incucyte Imagelock plates (Sartorius #Ba-04855) were used during imaging. A custom FIJI plugin, ROI Track Assistant, was developed and used to facilitate manual cell tracking. Fluorescent intensity data was analyzed using R to gate cell cycle phases. Observed fates were manually annotated based on morphology.

### Flow cytometry

Live-cell samples were analyzed using a modified ThermoFisher Attune NxT Acoustic Focusing Cytometer. Modifications enabling large-cell population detection have been previously described^69^. Briefly, the largest available blocker bar is installed over the lasers, thresholding and gating was conducting using SSC rather than FSC, and all area scaling factors were set to 0.6 prior to the experiment. DNA content was stained using Vybrant DyeCycle Violet (ThermoFisher #V35003). Data was analyzed using FlowJo v10.10.1. Statistics were run using GraphPad Prism 10.

## Code availability

All code used in data analysis and figure generation can be made available upon request.

## Antibodies

| Target | Species | Technique | Dilution | Manufacturer | Cat# | Figure |
|---|---|---|---|---|---|---|
| c-Myc | Rabbit | Western Blot | 1:800 | Cell Signaling Technology | 18583 | 1D,S1F |
| c-Myc | Rabbit | Immunofluorescence | 1:250 | Cell Signaling Technology | 18583 | 2B, S2A |
| Geminin | Mouse | Immunofluorescence | 1:25000 | Abcam | Ab104306 | 2B, S2A |
| B-Actin | Mouse | Western Blot | 1:5000 | MilliporeSigma | A5441 | 1D, S1F |
| Anti-Rabbit 800 | Goat | Western Blot | 1:20000 | LICOR | #926-32211 | 1F |
| Anti-Mouse 680 | Goat | Western Blot | 1:20000 | LICOR | 926-68070 | 1F |
| Anti-Rabbit HRP | Goat | Western Blot | 1:20000 | Azure Biosystems | AC2114 | 1D |
| Anti-Mouse HRP | Goat | Western Blot | 1:20000 | Azure Biosystems | AC2115 | 1D |
| Anti-Mouse Alexa Fluor Plus 488 | Goat | Immunofluorescence | 1:1000 | ThermoFisher | A11034 | 2B, S2A |
| Anti-rabbit Alexa Fluor Plus 647 | Goat | Immunofluorescence | 1:1000 | ThermoFisher | A21240 | 2B, S2A |

## Cell Lines

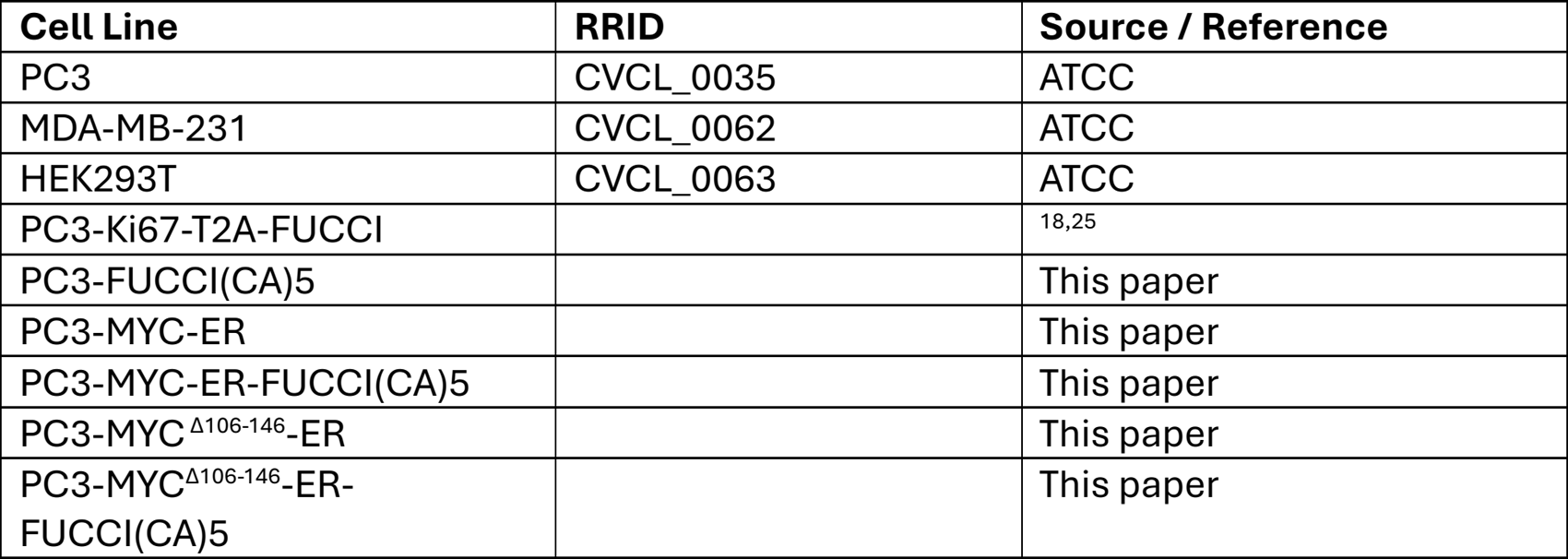

| **Cell Line** | **RRID** | **Source / Reference** |
|---|---|---|
| PC3 | CVCL_0035 | ATCC |
| MDA-MB-231 | CVCL_0062 | ATCC |
| HEK293T | CVCL_0063 | ATCC |
| PC3-Ki67-T2A-FUCCI |  | <sup>18,25</sup> |
| PC3-FUCCI(CA)5 |  | This paper |
| PC3-MYC-ER |  | This paper |
| PC3-MYC-ER-FUCCI(CA)5 |  | This paper |
| PC3-MYC<sup>Δ106-146</sup>-ER |  | This paper |
| PC3-MYC<sup>Δ106-146</sup>-ER-FUCCI(CA)5 |  | This paper |

## Plasmids

| **Plasmid** | **RRID** | **Source / Reference** |
|---|---|---|
| pLenti-FUCCI(CA)5 | Addgene_223176 | Addgene #223176 |
| pBABE-puro-cMycERTM |  | <sup>57</sup> |
| pBABE-puro-cMycERTMD106-143 |  | <sup>57</sup> |
| psPAX2 | Addgene_12260 | Addgene #12260 |
| pMD2 | Addgene_12259 | Addgene #12259 |

## Data Availability

| Data Type | Cell Line(s) | Condition(s) | GEO | Reference |
|---|---|---|---|---|
| scRNA-seq | PC3, MDA-MB-231 | Parental, cisplatin 1- and 10-day PTR, Doxetaxel 1- and 10-day PTR | GSE297299 | <sup>23,58</sup> |
| ATAC-seq | PC3, MDA-MB-231 | Parental, cisplatin 1- and 10-day PTR | GSE298905 | <sup>58</sup> |

## Software and Algorithms

| **Software** | **RRID** |
|---|---|
| fgsea | SCR_020938 |
| Bioconductor | SCR_006442 |
| DESeq2 | SCR_000154 |
| ggplot2 | SCR_014601 |
| CellProfiler | SCR_007358 |
| FIJI | SCR_002285 |
| FlowJo | SCR_008520 |
| GraphPad Prism | SCR_002798 |

---

**Figure S1.**
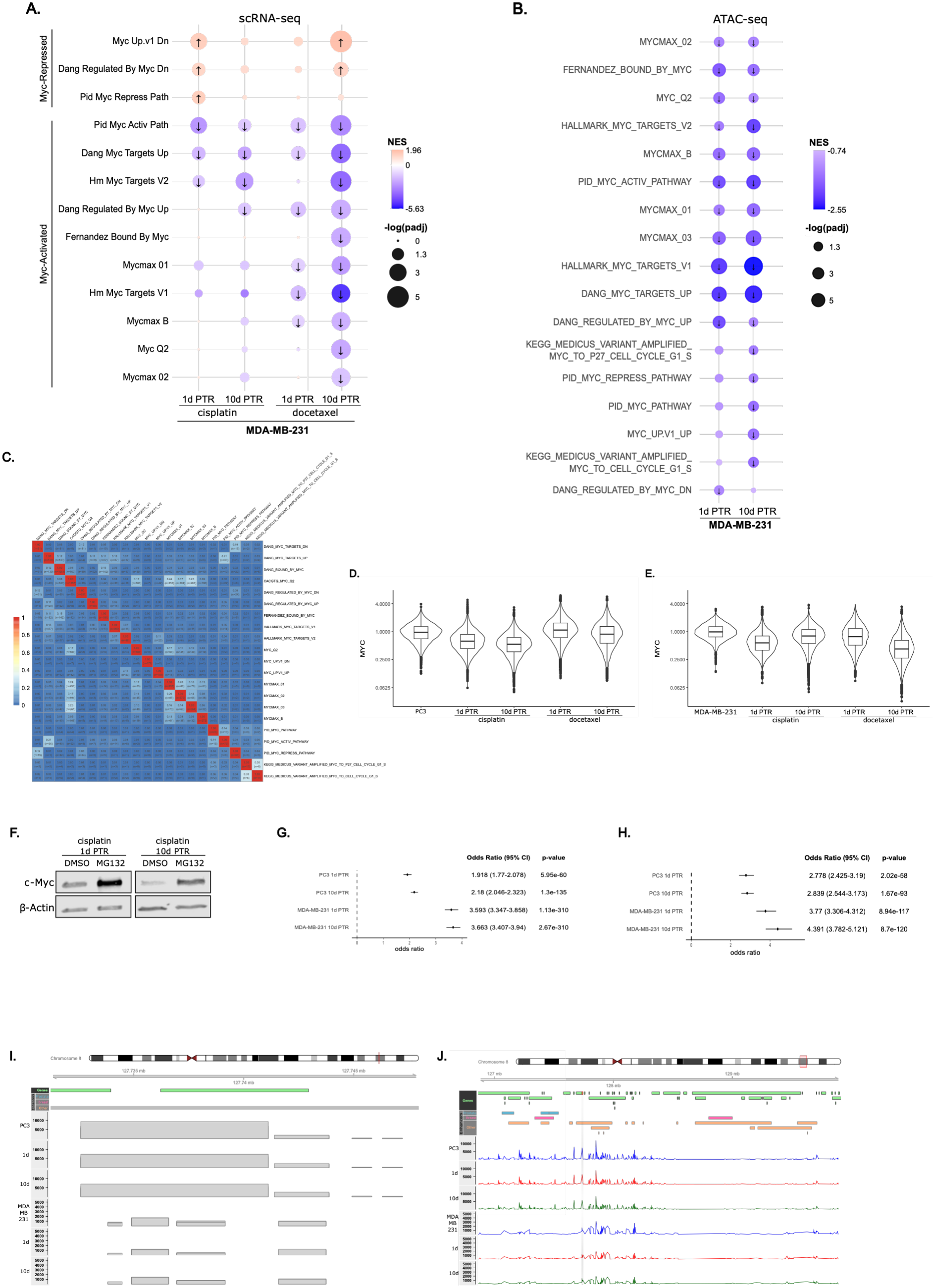
Endocycling cancer cells have a low-Myc phenotype. (A) scRNA-seq GSEA of Myc-targeted gene sets in MDA-MB-231 cells 1- and 10-days post cisplatin or docetaxel treatment removal. GSEA was run to compare Myc activity signatures in cells PTR against untreated proliferative cells. The bubble color corresponds to the net enrichment score (NES) and the size indicates the - log_10_(padj). Arrows show the direction of enrichment relative to their respective untreated parental cells. Bubbles without an arrow have an adjusted p-value > 0.05. (B) ATAC-seq GSEA of Myc-targeted gene sets in MDA-MB-231 cells 1- and 10-days post cisplatin treatment removal. GSEA was run to compare promoter accessibility of Myc target genes in cells PTR against untreated proliferative cells. Bubble color, size, and arrows are interpreted the same as panel A. (C) Western blot showing decreased Myc protein in MDA-MB-231 cells 10-days PTR compared to untreated proliferative MDA-MB-231 cells. (D) Jaccard similarity matrix of Myc target gene sets used in GSEA analysis for figures 1A-B and S1A-B. Color corresponds to Jaccard coefficient. (E) scRNA-seq log_2_-normalized expression of MYC in PC3 (E) and MDA-MB-231 (F) cells 1- and 10-days post cisplatin or docetaxel treatment. Expression was normalized to the median of the respective control population. Box plots indicate the median, 25^th^ and 75^th^ percentiles. Displayed dots are outliers. (G) Western blot of PC3 cells 1- and 10-days PTR pulsed with MG132, showing Myc protein accumulation after inhibition of the 26S proteasome. (H) Forest plot showing the odds ratio and 95% confidence intervals calculated from contingency tables comparing the presence/absence of the MYC DNA binding motif and decreased/increased accessibility of chromatin of all differentially accessible regions genome wide. (I) Forest plot showing the odds ratio and 95% confidence intervals calculated from contingency tables comparing the presence/absence of the MYC DNA binding motif and decreased/increased accessibility of chromatin of all differentially accessible promoter regions. (J) Normalized ATAC-seq counts of consensus peak set reads for the MYC locus. Green horizontal bars correspond to annotated genes in the region. Grey horizontal bars correspond to documented enhancers that regulate MYC expression. Data for each sample is represented as a bar chart. (K) Normalized ATAC-seq counts of consensus peak set reads within a 3mb window of the MYC locus. Green horizontal bars indicate annotated genes. Blue, pink, and orange vertical bars denote enhancer regions that regulate MYC expression in prostate, breast, and other cancer types, respectively. Data is displayed as a line graph showing the mean of 3 biological replicates. Dashed vertical lines mark the boundary of the MYC locus.

**Figure S2.**
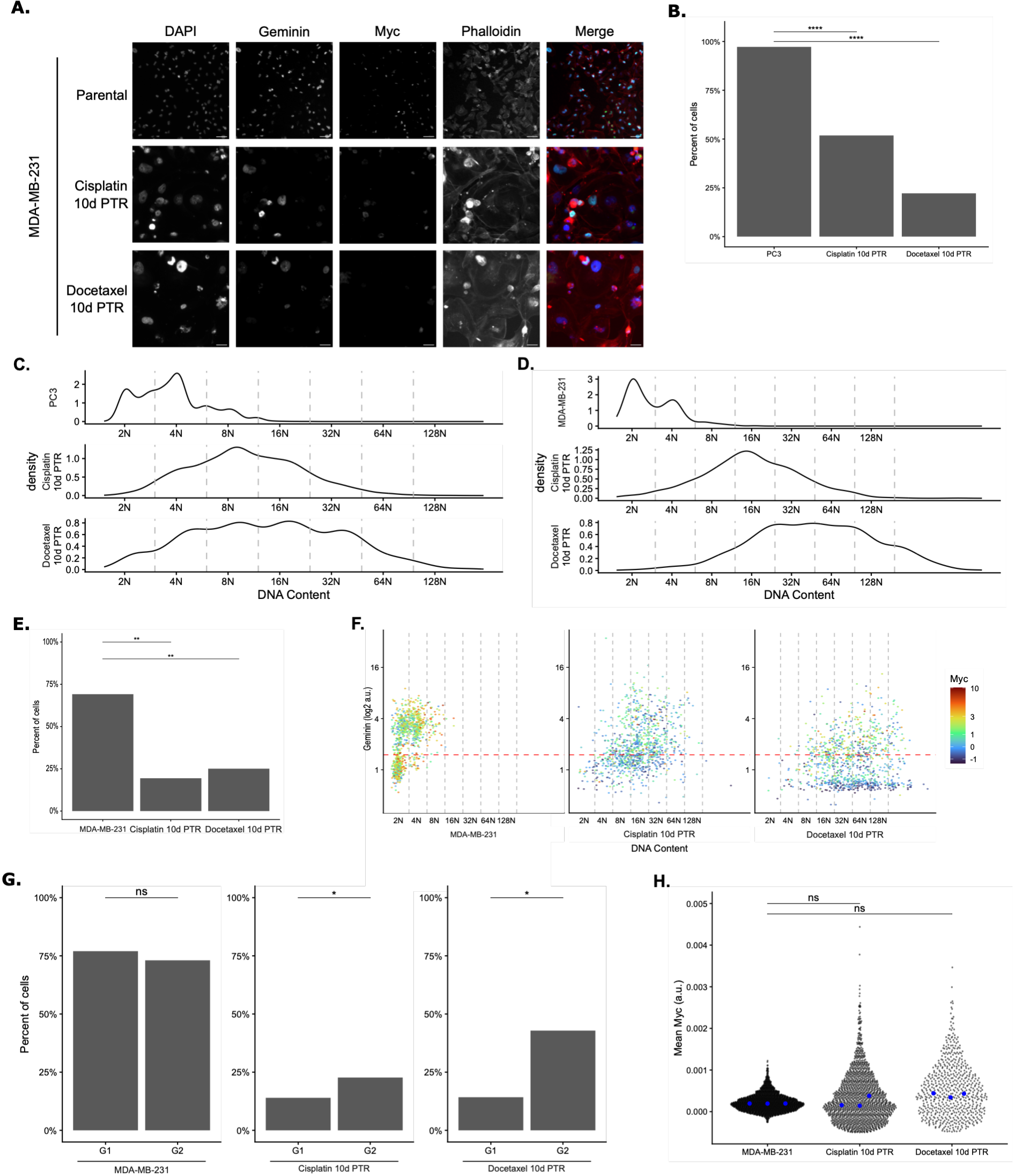
(A) Immunofluorescence images of untreated MDA-MB-231 cells and cells 10-days PTR of cisplatin or docetaxel. DAPI (blue), Geminin (cyan), Myc (green), and phalloidin (red). All cells imaged at 10X. Scale bar = 50µm. (B) Percent of Myc-positive cells in PC3, cisplatin 10d PTR, and docetaxel 10d PTR. Statistics were calculated in R using Dunnett’s test to compare the percent positivity in each post-treatment condition against the PC3 control. (Cisplatin 10d PTR vs PC3: p.adj = 0.0000781; Docetaxel 10d PTR vs PC3: p.adj = 0.00000418) (C) Density plot showing the DNA content of PC3 cells, cisplatin 10d PTR and docetaxel 10d PTR. (D) Density plot showing the DNA content of MDA-MB-231 cells, cisplatin 10d PTR and docetaxel 10d PTR. (E) Percent of Myc-positive cells in MDA-MB-231, cisplatin 10d PTR, and docetaxel 10d PTR. Statistics were calculated in R using Dunnett’s test to compare the percent positivity in each post-treatment condition against the MDA-MB-231 control. (Cisplatin 10d PTR vs MDA-MB-231: p.adj = 0.00199; Docetaxel 10d PTR vs MDA-MB-231: p.adj = 0.00368). (F) Quantification of MDA-MB-231 parental cells, 10-days PTR from cisplatin, and 10-days PTR from docetaxel. Each dot represents one cell. The color of the dot corresponds to the z-score normalized Myc expression detected. Data from three biological replicates were merged after internal normalization and 2000 random cells per condition were plotted. **(G)** Percent of cells positive for Myc staining in G1 and G2 phases of the cell cycle by experimental condition. Myc-positive was defined mean nuclear intensity greater than the 99^th^ percentile of the respective no-primary control. Statistics were calculated in R using Dunnett’s test to compare the percent of Myc-positive cells in G1 vs G2 for each sample. (MDA-MB-231p.adj = 0.135; Cisplatin 10d PTR p.adj = 0.0.0228; Docetaxel 10d PTR p.adj = 0.0.000355). (H) Quasirandom scatter plot showing the mean nuclear Myc intensity in G2 cells for each condition. All cells from each replicate are shown. Blue dots represent the median of each biological replicate used for statistical comparisons. Statistics were calculated in R using Dunnett’s test to compare the median expression in each each group against the MDA-MB-231control. (Cisplatin 10d PTR vs MDA-MB-231: p.adj = 0.876; Docetaxel 10d PTR vs MDA-MB-231: p.adj = 0.0658).

**Figure S3.**
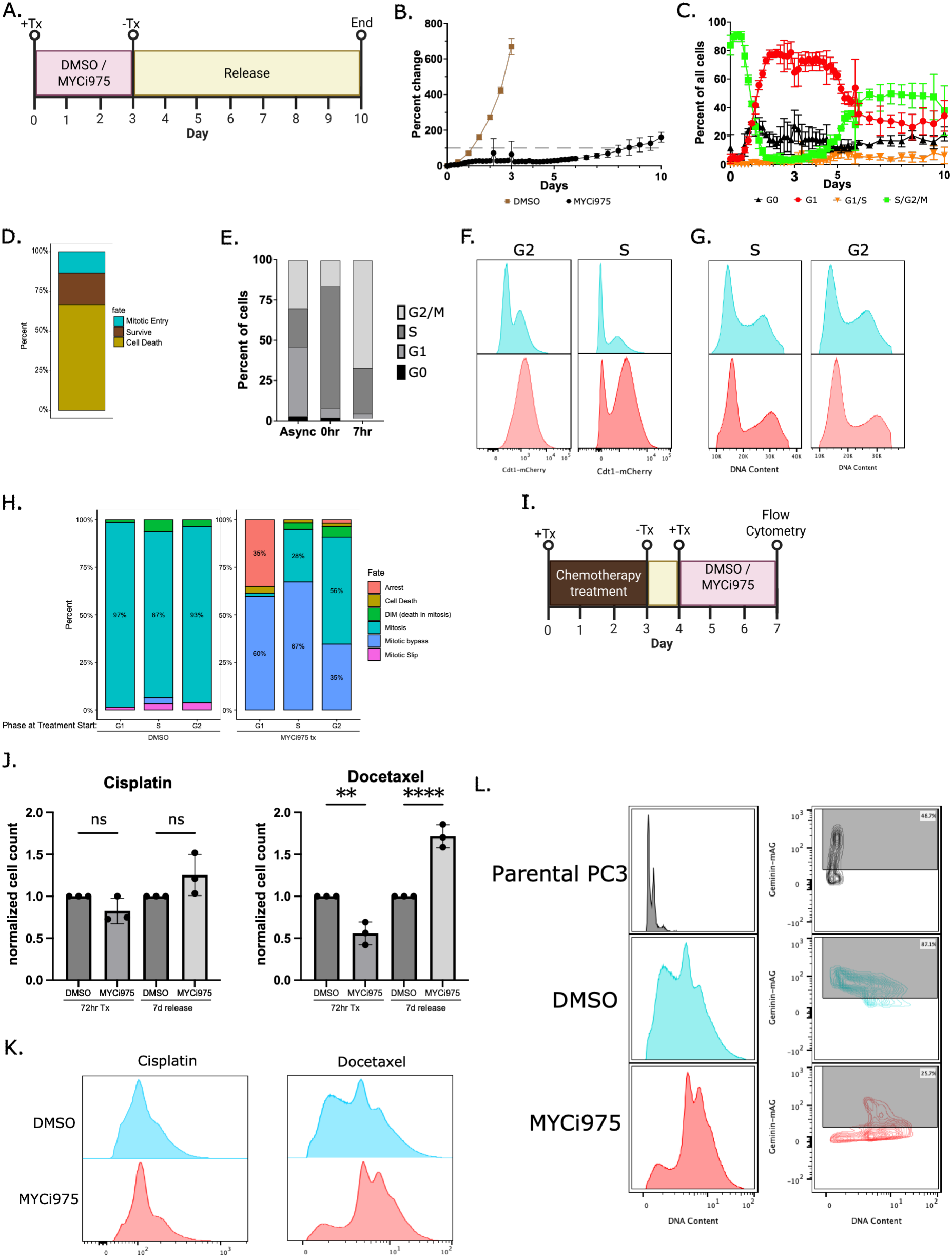
(A) Experimental schema. The experiment described in figure 3A was extended to monitor cells through a 7-day recovery period after drug washout. (B) Extended data of figure 3B showing percent change in cell count following a 7-day treatment release. Day 0 indicates treatment start. Treatment was removed on day 3 and cells were cultured in fresh media through day 10. Dashed line at 100% indicates one full cell doubling. DMSO control cells were only counted through the 72-hour treatment window. (C) Extended data of figure 3C showing cell cycle distribution through the 72-hour MYCi975 treatment and 7-day recovery. (D) Mapped fates of cells that bypassed mitosis in response to MYCi975 treatment, shown in figure 3E. (E) Synchronization controls showing S phase enrichment at 0-hours post thymidine release and G2 enrichment 7-hours post thymidine release. (F) Flow cytometry histograms of Cdt1-mCherry in synchronized cells treated with DMSO (blue) or MYCi975 (red). Y-axis is normalized to the Mode. (G) Flow cytometry DNA content histograms of synchronized cells treated with DMSO (blue) or MYCi975 (red). (H) Experimental schema. Ki-67-T2A-FUCCI-expressing PC3 cells were treated for 72-hours with either cisplatin or docetaxel. Cells 1d PTR were subsequently treated with DMSO or MYCi975 for 72-hours, then harvested for flow cytometry to analyze DNA content and reporter expression. (I) Cell viability of 1d PTR cells treated with MYCi975 or DMSO at the end of the 72-hour treatment or after a 7-day recovery. Cell counts for each biological replicate were normalized to the respective vehicle control. (J) DNA content of cells 1d PTR from cisplatin or docetaxel after 72-hours of DMSO (blue) or MYCi975 (red) treatment. (K) DNA content histograms and DNA vs Geminin-mAG contour plots of parental PC3 (grey), docetaxel 1-day PTR cells treated with DMSO (blue), and docetaxel 1-day PTR cells treated with MYCi975 (red).

